# Multiomic Atlas of Pancreatic Solid Pseudopapillary Neoplasms Identifies Acinar Cells as a Potential Cell of Origin

**DOI:** 10.64898/2026.11.28.769795

**Authors:** Biren Reddy, Maria Korah, Rishik Bethi, James P. Agolia, Rosyli F. Reveron-Thornton, Renceh AB Flojo, Kaylin A Yip, Amanda Gonçalves, Angela D. Tabora, Peter Y Xie, Chia-Hsin Hsu, Chuner Guo, Victoria E. Sanchez, Beatrice Sun, Derrick C. Wan, Jeffrey A Norton, Amanda R. Kirane, Brendan Visser, George A. Poultsides, Byrne Lee, Deshka S. Foster, Maggie M. Lam, Michael T. Longaker, Daniel Delitto

## Abstract

**Purpose:** Solid pseudopapillary neoplasms (SPNs) of the pancreas are rare tumors with limited treatment options whose underlying biology and developmental origins remain poorly understood. We sought to better understand the molecular mechanisms underlying SPN development and progression.

**Experimental Design:** We performed single-cell RNA sequencing (scRNA-seq) on SPNs from five patients and spatial multiomic profiling of 29 tissue sections from ten patients.

**Results:** scRNA-seq identified three predominant tumor states: a PRSS1+/CPA1+ acinar-like state, a SPARC+/CTNNB1+ state enriched for Wnt/β-catenin signaling and early epithelial-mesenchymal transition (EMT), and a FN1+/LTBP4+ state exhibiting a more advanced EMT program. Spatial profiling revealed distinct distributions of these tumor states: CPB1+ cells were found near normal acinar tissue, MYH11+ cells around pseudopapillary structures, and FN1+ cells within highly cellular tumor regions. Furthermore, the scRNA-seq and spatial transcriptomic trajectory analyses suggested a progression from normal acinar cells through the acinar-like state toward EMT-associated tumor states.

**Conclusions:** Together, these findings reveal transcriptional tumor states and support a model of SPN development involving a potential acinar origin.

**STATEMENT OF TRANSLATIONAL RELEVANCE:** Solid pseudopapillary neoplasms (SPNs) of the pancreas are rare tumors that predominantly affect young women. Treatment is limited to surgical resection, which can carry substantial morbidity, and no established systemic treatment options exist. Despite these clinical challenges, the underlying biology of SPN remains poorly understood. Through integrated single-cell RNA sequencing and spatial multiomic profiling, we identified three predominant tumor states with acinar-like, early epithelial-mesenchymal transition (EMT), and advanced EMT transcriptional programs. Our findings also support a potential acinar cell origin of SPN, with a developmental progression from normal acinar cells through an acinar-like tumor state toward increasingly EMT-associated states. This improved understanding of SPN biology may help identify new therapeutic targets, potentially providing treatment options for patients with advanced disease while reducing the need for extensive pancreatic resection and its associated morbidity.

## INTRODUCTION

Solid pseudopapillary neoplasms (SPNs) of the pancreas are rare epithelial neoplasms that account for approximately 1-2% of exocrine pancreatic tumors and predominantly affect young women in the second to fourth decades of life (1). Without routine imaging-based screening, SPNs are often large and can be symptomatic at the time of diagnosis (2–4). Surgery remains the mainstay of treatment for SPN, as there are no established systemic therapies (5). However, pancreatic resection is associated with substantial morbidity and complication rates, ranging from 6.7% to over 30% depending on the procedure (6). Complications of pancreatic surgery include endocrine and exocrine insufficiency, potentially life-threatening postoperative pancreatic fistulas, and long-term sequelae such as incisional hernias and small bowel obstruction (7–11). Approximately 20% of patients report diminished quality of life 3-6 years after surgery (6). Additionally, a subset of SPNs behave aggressively, with local invasion or distant metastasis reported in 10-33% of cases (12–16). For these patients, outcomes are harder to predict, and treatment options remain limited. An effective systemic therapy could provide treatment options for patients with advanced disease and allow for less invasive surgical approaches in other patients, potentially reducing postoperative morbidity.

Despite growing recognition of these clinical challenges, fundamental questions about SPN biology remain unanswered. Genomic studies have identified recurrent activating *CTNNB1* mutations in SPNs, implicating Wnt/β-catenin signaling as a driver of tumorigenesis (17–21). However, these genetic findings have not translated into effective targeted therapies (17). Additionally, immunohistochemical studies have demonstrated heterogeneous expression of markers including vimentin, β-catenin, claudin-5, progesterone receptor, and CD10, suggesting that the complexity of SPN biology is not fully explained by its common genetic driver (19, 21–24). The cell of origin of SPN is also unknown, with proposed hypotheses including genital ridge, pancreatic endocrine, ductal, and pluripotent embryonic progenitor cells (12, 22, 25–27). Transcriptomic studies of SPNs also remain limited, although one bulk expression study identified *ABCD1* as a potential diagnostic marker (28). However, bulk transcriptomic approaches are limited in their ability to resolve cellular populations, like conserved tumor, stromal, and immune cells transcriptomic programs, as well as their spatial organization, leaving important aspects of SPN biology unexplored (29).

To address these gaps, we performed probe-based single-cell RNA sequencing (scRNA-seq) and matched spatial multiomic profiling of SPNs to identify distinct tumor cell states, map their distribution within tumors, and investigate their developmental origins. Together, these approaches provide a comprehensive molecular and spatial framework for studying SPN biology.

## RESULTS

### Single-cell RNA sequencing identifies the major cellular populations in SPN

To investigate the transcriptomic landscape of pancreatic SPNs, we profiled tumor specimens from 5 patients using scRNA-seq (**Fig. 1A**). All patients were women aged 22 to 55 years at the time of resection, and their clinical characteristics are summarized in **Table 1**. Following demultiplexing and quality control, 86,618 cells were retained for downstream scRNA-seq analyses. Clustering followed by canonical marker-based annotation identified several major cellular compartments, including tumor, acinar, immune, and stromal cells (**Fig. 1B-D**). Tumor cells were the predominant population in all samples (**Fig. 1E**). Compared with non-tumor populations, tumor cells were enriched for markers associated with Wnt/β-catenin signaling, including *APCDD1*, *DKK3*, and *NKD1* (**Supplementary Table S1**) (30–32). This finding is consistent with prior bulk transcriptomic studies reporting Wnt/β-catenin pathway activation in SPN (33, 34). Overall, these results identify the major cell populations in SPN and Wnt/β-catenin-associated transcriptional markers enriched in tumor cells.

**Figure 1.**
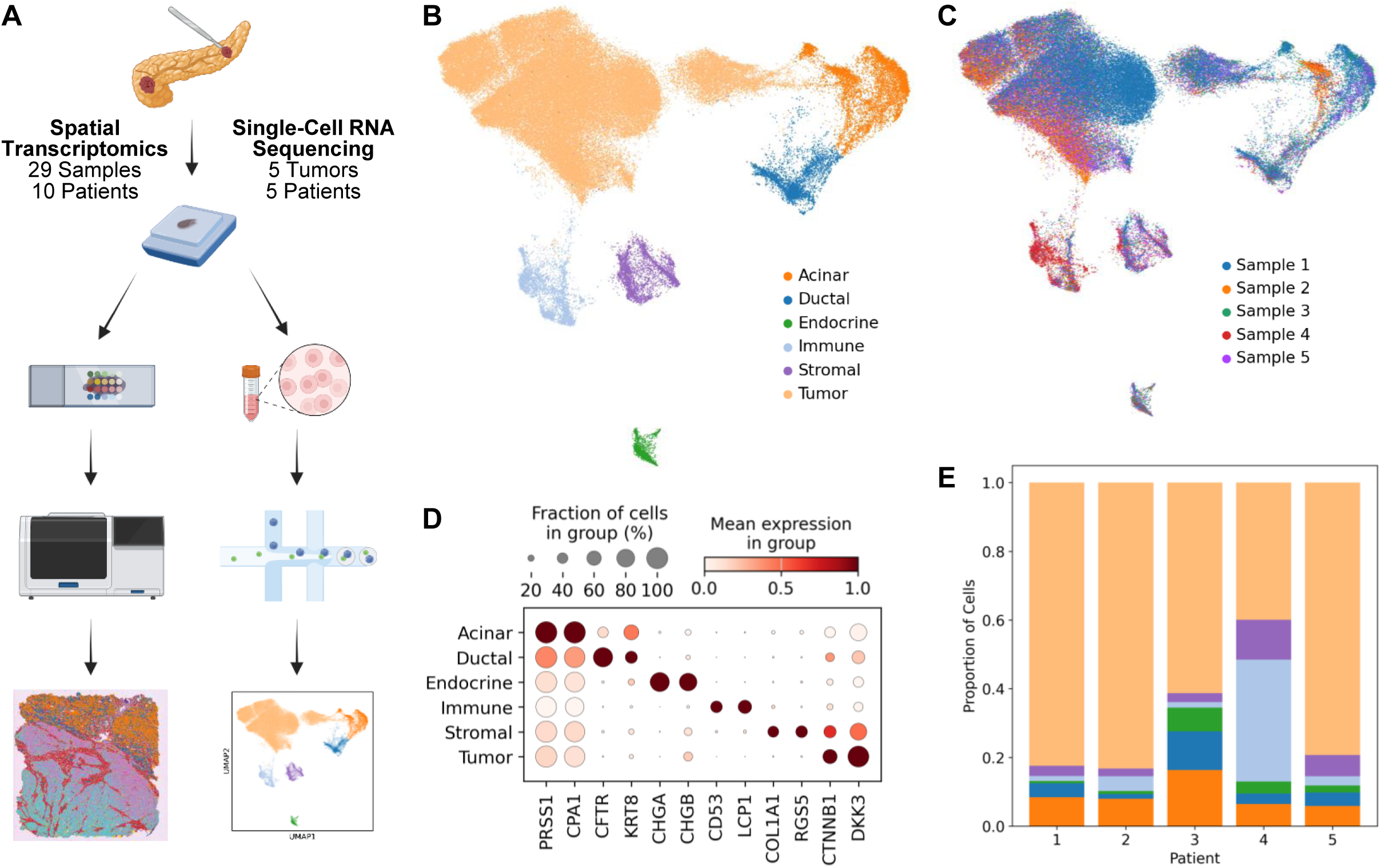
scRNA-seq transcriptomic atlas of SPN. (**A**) Study design. FFPE specimens from five patients with SPN were profiled using 10x Genomics Flex scRNA-seq. G4X spatial transcriptomics was performed on 29 tissue sections from 10 patients, including the five patients represented in the scRNA-seq cohort. (**B**) Harmony-integrated UMAP of 86,618 cells colored by cell type. (**C**) Harmony-integrated UMAP colored by patient sample. (**D**) Dot plot of canonical marker-gene expression across annotated cell populations. Dot size indicates the percentage of cells expressing each gene, and color indicates mean expression. (**E**) Cell-type composition of each patient sample. Colors correspond to the legend in **B**.

**Table 1.** Clinical characteristics of the study cohort. Summary of the clinical characteristics of each patient. Specimens from all 10 patients were included in G4X in situ multiomic profiling, including five patients who also underwent scRNA-seq profiling. Abbreviations: IHC, immunohistochemistry; PR, progesterone receptor; NA, not applicable.

| **Patient** | **Race** | **Ethnicity** | **Age at Surgery** | **Location** | **Tumor Size** | **Positive Lymph Nodes** | **scRNA-seq** | **IHC** |
|---|---|---|---|---|---|---|---|---|
| 1 | White | Non-Hispanic | 21 | Pancreatic body and tail | 8.6 x 7.8 x 4.5 cm | No | No | Nuclear beta-catenin<br>Negative chromogranin<br>Negative synaptophysin<br>Positive PR |
| 2 | White | Non-Hispanic | 20 | Pancreatic body | 10.0 x 8.5 x 6.6 cm | No | No | Nuclear beta-catenin<br>Negative chromogranin<br>Positive synaptophysin |
| 3 | White | Non-Hispanic | 36 | Pancreatic tail | 2.5 x 2.5 x 2.0 cm | No | No | Nuclear beta-catenin<br>Negative chromogranin<br>Positive synaptophysin |
| 4 | Asian | Non-Hispanic | 27 | Pancreatic tail | 4.9 x 4.2 x 2.8 cm | No | No | Nuclear beta-catenin<br>Positive PR |
| 5 | Other | Hispanic/Latino | 40 | Pancreatic body | 3.2 x 3.2 x 2.7 cm | No | No | Nuclear beta-catenin<br>Negative chromogranin<br>Positive synaptophysin<br>Positive PR |
| 6 | White | Non-Hispanic | 55 | Pancreatic body | 3.2 x 2.8 x 2.0 cm | No | Yes | Nuclear beta-catenin<br>Negative chromogranin<br>Positive synaptophysin<br>Positive PR |
| 7 | Other | Hispanic/Latino | 22 | Pancreatic tail | 4.0 x 3.2 x 2.4 cm | No | Yes | Cytoplasmic beta-catenin<br>Negative chromogranin<br>Negative synaptophysin |
| 8 | White | Non-Hispanic | 36 | Pancreatic tail | 1.1 x 0.9 x 0.3 cm | No | Yes | Nuclear beta-catenin<br>Negative chromogranin<br>Negative synaptophysin<br>Positive PR |
| 9 | NA | Hispanic/Latino | 27 | Pancreatic tail | 2.1 x 1.8 x 1.6 cm | Yes | Yes | Nuclear beta-catenin<br>Negative chromogranin<br>Positive PR |
| 10 | White | Hispanic/Latino | 39 | Pancreatic head | 3.9 x 2.9 x 2.4 cm | No | Yes | Nuclear and cytoplasmic beta-catenin<br>Negative chromogranin |

### SPN tumor states suggest a progression from acinar-like to mesenchymal phenotypes

Despite a shared Wnt/β-catenin transcriptional program and near-universal CTNNB1 mutations, SPNs exhibit considerable histologic and immunophenotypic heterogeneity. Thus, we investigated whether distinct tumor cell transcriptional states might contribute to this heterogeneity. Following the exclusion of a low-quality cell population (**Supplementary Fig. S1A-H**), three predominant transcriptional states, *PRSS1+/CPA1+*, *SPARC+/CTNNB1+*, and *FN1+/LTBP4+*, as well as a smaller *FOS+/JUN+* population were identified (**Fig. 2A** and **B**). Subsequent analyses focused on the three predominant tumor states, which were present in all five patients but varied in their relative proportions across tumors (**Fig. 2C**).

**Figure 2.**
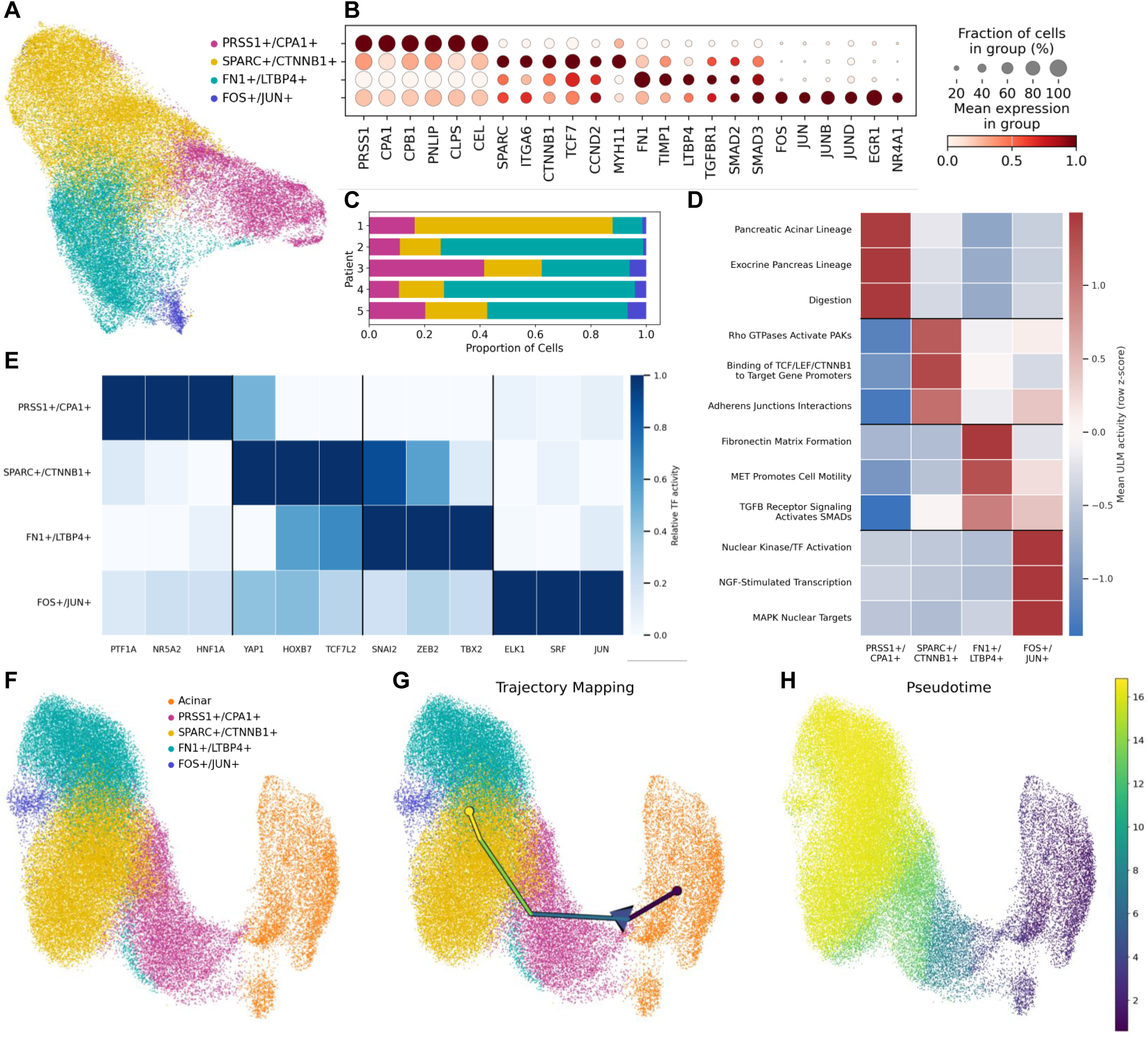
Transcriptional tumor states in SPN. (**A**) UMAP of 48,947 quality-filtered tumor cells colored by tumor state. (**B**) Dot plot of genes associated with distinct biological programs across the tumor states. Dot size indicates the percentage of cells expressing each gene, and color indicates mean expression. (**C**) Tumor-state composition of each patient. (**D**) Heatmap of representative Reactome pathway activities across tumor states inferred using decoupleR ULM. (**E**) Heatmap of inferred transcription factor activities across tumor states using CollecTRI regulons. (**F**) UMAP of normal acinar cells and tumor cells colored by cell state. (**G**) scFates trajectory rooted in the normal acinar population. (**H**) Pseudotime projected onto the UMAP.

The *PRSS1*+/*CPA1*+ tumor state retained a strong pancreatic exocrine identity, with broad expression of genes involved in pancreatic acinar cell digestive function as well as upregulation of pancreatic exocrine and digestive pathways (**Fig. 2A, B, and D**). *PRSS1+/CPA1+* cells also showed increased activity of acinar cell regulators, including *PTF1A*, which drives acinar differentiation, and *NR5A2*, which maintains acinar cell identity and function (**Fig. 2E**) (35,36). Together, these findings suggest that this tumor state retains a pancreatic acinar identity.

The *SPARC*+/*CTNNB1*+ tumor state demonstrated features of early epithelial-mesenchymal transition (EMT), with expression of early EMT genes such as *SPARC* and *ITGA6* (**Fig. 2A and B**) (37, 38). Additionally, these cells were enriched for pathways and genes associated with cytoskeletal remodeling, changes in cell polarity, and migration, including increased Rho family GTPase signaling and expression of *MYH11* (**Fig. 2B and D**) (39). This state also showed increased inferred activity of transcriptional regulators involved in promoting mesenchymal gene expression and repressing epithelial genes, such as *YAP1* and *HOXB7* (**Fig. 2E**) (40, 41). Furthermore, the *SPARC+/CTNNB1+* tumor state exhibited increased Wnt/β-catenin signaling. This was supported by the enrichment of genes and pathways involved in TCF/LEF-mediated β-catenin transcription, along with increased expression of downstream Wnt target genes (**Fig. 2A, B, and D**) (42–44). *SPARC+/CTNNB1+* cells also showed increased inferred activity of Wnt signaling effectors including *TCF7L2* (**Fig. 2E**) (45). Given the established role of Wnt/β-catenin signaling in promoting EMT, this pathway may contribute to the early EMT phenotype observed in these cells (46). Overall, these results indicate that the *SPARC*+/*CTNNB1*+ state represents a Wnt-associated early EMT program.

The *FN1*+/*LTBP4*+ tumor state showed features consistent with a later stage of EMT compared with the *SPARC*+/*CTNNB1*+ state, including higher expression and activity of canonical EMT markers and transcription factors, respectively (**Fig. 2A, B, and E**) (47–49). The *FN1+/LTBP4+* population also demonstrated upregulation of TGF-β/SMAD signaling, a major driver of EMT, supported by both gene expression and pathway analyses (**Fig. 2A, B, D, and E**) (50–53). Furthermore, this state showed increased c-MET pathway activity, which contributes to EMT and cell migration (**Fig. 2D and E**) (54). These findings suggest that the *FN1+/LTBP4+* state represents an EMT program with a more advanced EMT phenotype compared to the *SPARC+/CTNNB1+* state.

A comparison of the three predominant tumor states revealed opposing patterns of acinar and EMT-associated signatures. Acinar gene expression was highest in the *PRSS1+/CPA1+* state and progressively decreased across the *SPARC+/CTNNB1+* and *FN1+/LTBP4+* states, whereas expression of EMT-associated genes increased in the same order (**Fig. 2B, D, and E**). Together, these gradients and the acinar identity of the *PRSS1+/CPA1+* state suggested a potential developmental progression from normal acinar cells through an acinar-like tumor state toward increasingly EMT-associated states. To investigate this relationship, we performed trajectory inference using scFates, with normal acinar cells as the trajectory root. scFates trajectory analysis supported this hypothesis, revealing a progression from normal acinar cells through the *PRSS1+/CPA1+* acinar-like state to the *SPARC+/CTNNB1+* and *FN1*+/*LTBP4*+ EMT states (**Fig. 2F-H**). To assess whether the inferred trajectory was represented across individual tumors, we visualized the pooled scFates trajectory and pseudotime distributions separately for each patient. The ordering of normal acinar, acinar-like tumor, and EMT-associated tumor populations was consistently observed across all five specimens (**Supplementary Fig. S2**). Collectively, these analyses identify distinct SPN tumor states and suggest a developmental progression from normal acinar cells through an acinar-like tumor state toward states with increasing EMT-associated features.

### Spatial multiomic profiling identifies the cellular architecture of SPN

Given the potential developmental trajectory from normal acinar cells to SPN tumor states, we investigated whether the spatial distribution of the tumor states supported the inferred progression and how they related to SPN histologic patterns. We performed G4X in situ multiomic profiling of 29 formalin-fixed, paraffin-embedded (FFPE) tissue sections from 10 patients, evaluating 309 genes and 16 protein markers. The clinical characteristics of this cohort are summarized in **Table 1**. Following segmentation and quality control, 3,445,381 cells were retained for downstream analysis. Clustering and annotation using canonical markers identified tumor cells as well as acinar, ductal, stromal, vascular, and immune cell populations (**Fig. 3A and B**). Tumor cells accounted for the majority of cells across the cohort, and the proportions of acinar, ductal, stromal, vascular, and immune cells varied between patients (**Fig. 3C**). Among immune cells, macrophages represented the largest immune population in most specimens (**Supplementary Fig. S3A-C**). Spatial proteomic profiling further supported the transcriptomic annotations of immune cell types, with CD68 and CD3 protein expression localized to macrophage and T cell-rich regions, respectively (**Supplementary Fig. S3D and E**).

**Figure 3.**
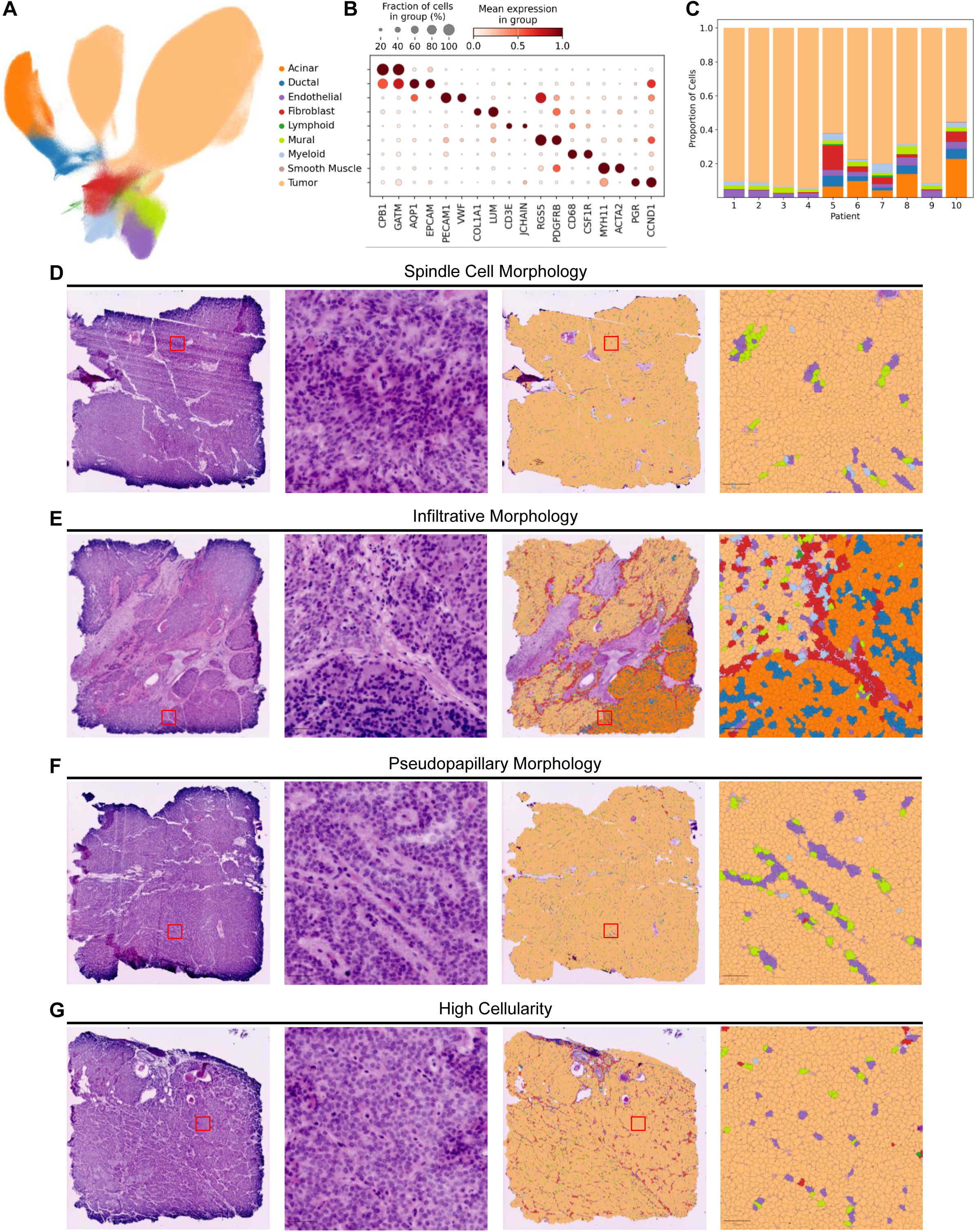
Cellular and spatial architecture of pancreatic SPN. (**A**) UMAP of 3,445,381 cells from 29 G4X tissue sections, colored by annotated cell type. (**B**) Dot plot of canonical marker-gene expression across spatially annotated cell populations. Dot size indicates the percentage of cells expressing each gene, and color indicates mean expression. (**C**) Cell-type composition by patient. (**D-G**) Representative fluorescent H&E images and corresponding cell-type annotation maps shown at low and high magnification, illustrating spindle cell (**D**), infiltrative (**E**), pseudopapillary (**F)**, and high cellularity (**G**) morphologies.

While pseudopapillary architecture is a defining histologic feature of SPN, we investigated whether other histologic patterns were present in SPN and how cell populations were organized within these regions. Histopathologic examination revealed distinct spindle cell, infiltrative, and highly cellular regions in addition to the pseudopapillary pattern. In regions with spindle cell morphology, tumor cells formed dense sheets with scattered stromal and immune cells (**Fig. 3D**). Infiltrative regions contained a mixture of tumor, acinar, stromal, and immune cells, with tumor cells extending into adjacent nonmalignant tissue (**Fig. 3E**). Pseudopapillary regions displayed tumor cells arranged around fibrovascular structures, with stromal and vascular cells distributed along these structures (**Fig. 3F**). Regions of high cellularity contained densely packed tumor cells with few nonmalignant cells (**Fig. 3G**). Overall, these findings highlight the histologic heterogeneity of SPN and the cellular compositions associated with each pattern.

### SPN tumor states are associated with distinct histologic patterns

Given the tumor states and histologic heterogeneity identified in SPN, we examined whether specific tumor states were associated with particular histologic patterns. To conduct this investigation, we identified spatial tumor populations corresponding to the tumor states defined by the scRNA-seq analysis. The *PRSS1+/CPA1+*, *SPARC+/CTNNB1+*, and *FN1+/LTBP4+* states corresponded to *CPB1+*, *MYH11+*, and *FN1+* spatial transcriptomic populations, respectively (**Fig. 4A-C**). In several sections, *CPB1*+ tumor cells, corresponding to the *PRSS1*+/*CPA1*+ acinar-like state in the scRNA-seq analysis, were observed near the interface between tumor and adjacent normal acinar cells (**Fig. 4D**). Together, the spatial proximity of these populations and the transcriptional trajectory from normal acinar cells to acinar-like tumor cells provide support for a potential acinar origin of SPN. *MYH11*+ tumor cells, corresponding to the *SPARC*+/*CTNNB1*+ state of the scRNA-seq analysis associated with early EMT and Wnt/β-catenin signaling, were enriched in pseudopapillary regions surrounding blood vessels (**Fig. 4E**). Pseudopapillary structures are thought to form when tumor cells far from blood vessels lose cohesion and degenerate, resulting in stalks of tumor cells surrounding a central vascular core (55). The increased Wnt/β-catenin signaling and early EMT-associated features of the *MYH11+* tumor state may contribute to reduced cell-cell adhesion and the formation of pseudopapillary structures. *FN1*+ tumor cells, corresponding to the *FN1*+/*LTBP4*+ EMT state in the scRNA-seq analysis, were found in regions of dense tumor cells (**Fig. 4F**). Overall, these results demonstrate that SPN tumor states are associated with specific histologic patterns, potentially reflecting differences in their functional roles within the tumor.

**Figure 4.**
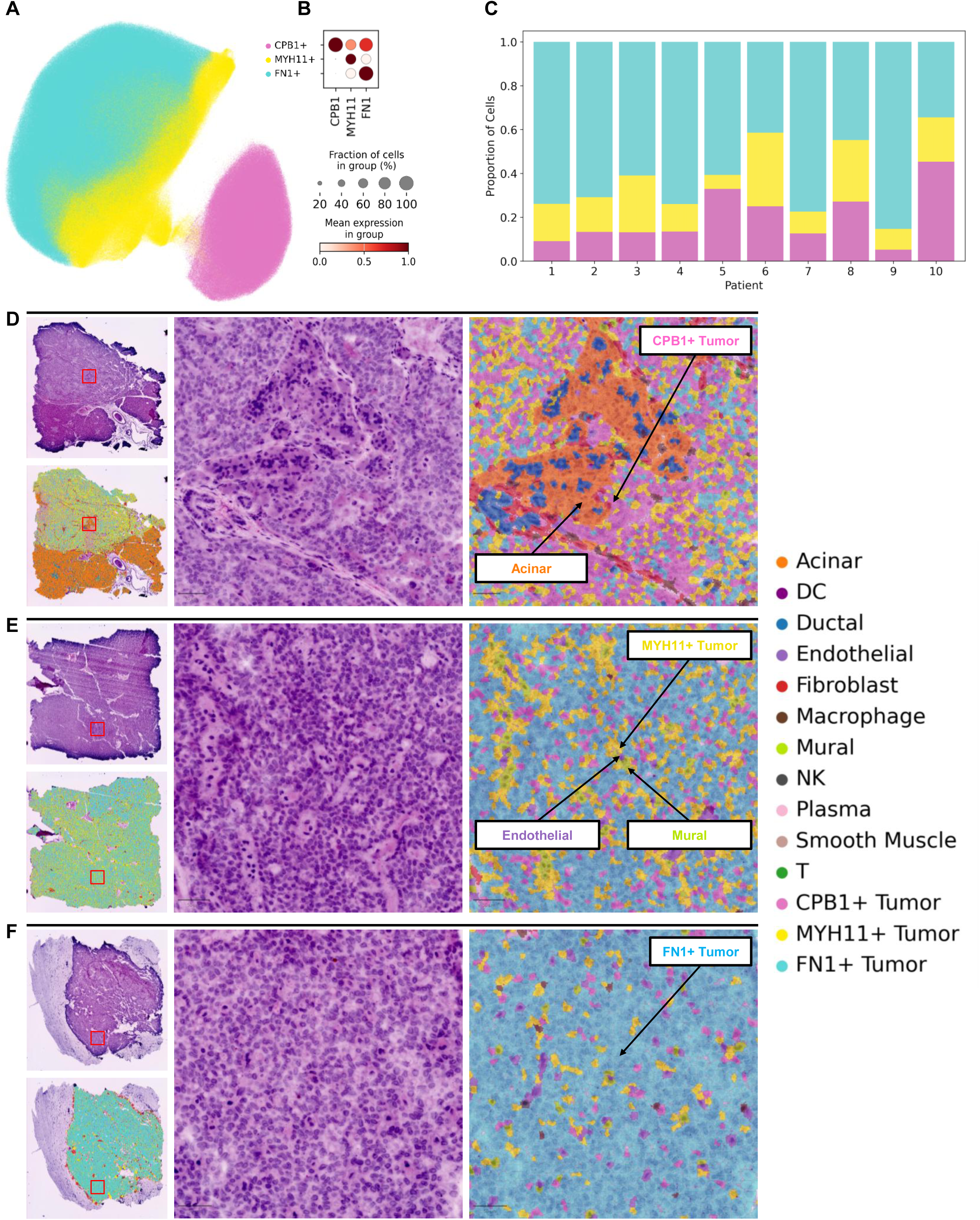
Spatial organization of SPN tumor states. (**A**) UMAP of spatial tumor cells colored as CPB1+, MYH11+, or FN1+. (**B**) Dot plot of marker-gene expression across the three spatial tumor states. Dot size indicates the percentage of cells expressing each gene, and color indicates mean expression. (**C**) Proportional tumor-state composition by patient. (**D-F**) Representative spatial examples highlighting the morphological patterns associated with CPB1+ (**D**), MYH11+ (**E**), and FN1+ (**F**) tumor cells.

### Spatial transcriptomic analysis supports an acinar-associated developmental trajectory in SPN

The scFates trajectory analysis suggested a potential developmental progression from normal acinar cells through acinar-like tumor cells toward increasingly EMT-associated states. The association of these tumor states with distinct histologic patterns further suggested that they represent populations with distinct biological functions. Together, these findings led us to hypothesize that this developmental progression would be reflected in spatial patterns between normal acinar cells and the different tumor states. Consistent with this hypothesis, several tissue sections contained a spatial gradient extending from normal acinar cells through *CPB1*+ acinar-like tumor cells toward *MYH11+* and *FN1+* tumor cells (**Fig. 5A-D**). We therefore performed spatial trajectory analysis using stLearn to quantitatively assess the observed progression. The resulting trajectory extended from normal acinar cells through *CPB1*+ acinar-like tumor cells toward *MYH11*+ tumor cells, consistent with the developmental trajectory inferred from scFates (**Fig. 5E-G, and Supplementary Fig. S4**). Together, the concordant scFates and stLearn trajectories support a model in which SPNs arise from acinar cells and progress through an acinar-like tumor state toward states with increasing EMT-associated features.

**Figure 5.**
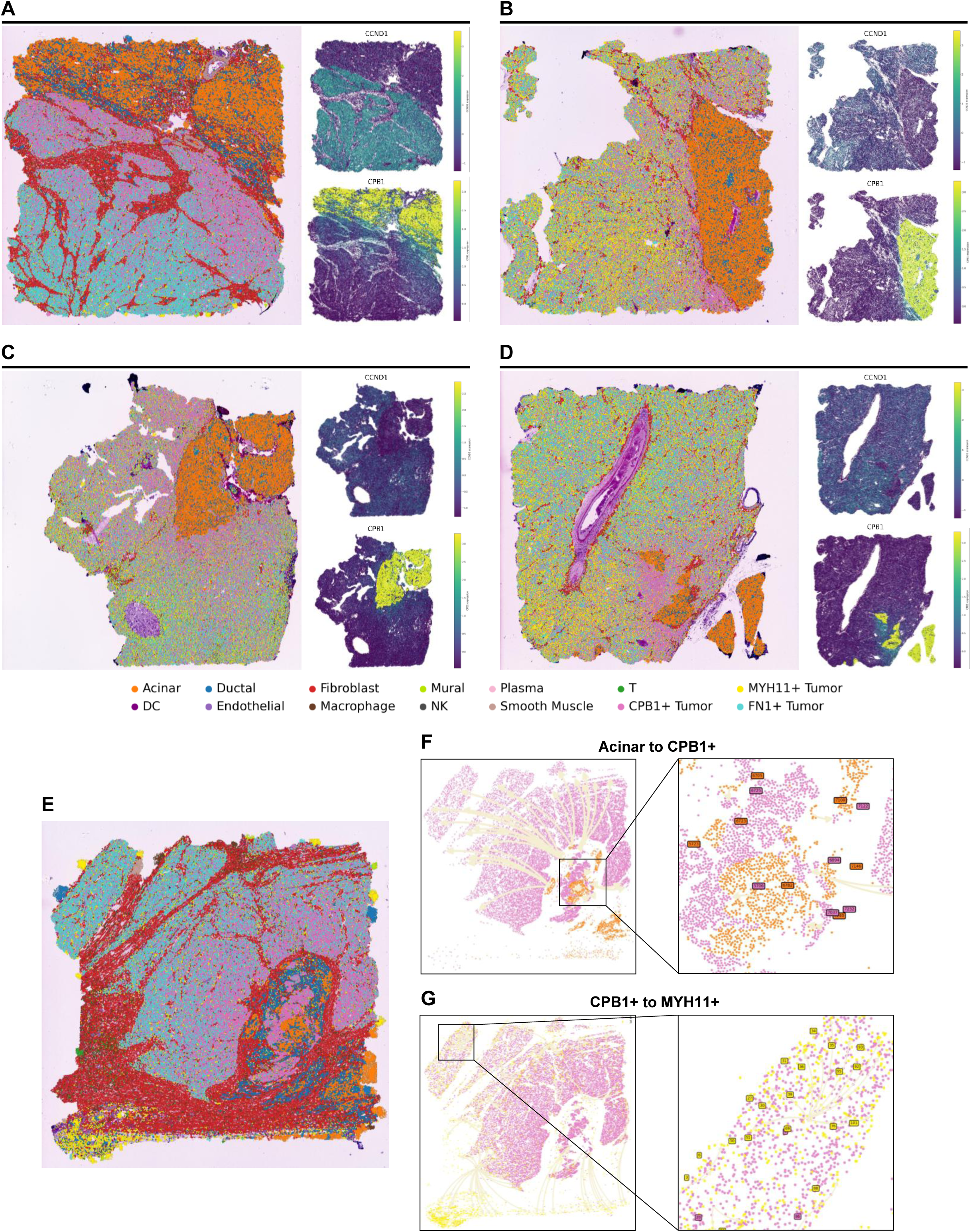
Spatial relationship between acinar and SPN tumor states. (**A-D**) Representative tissue sections showing spatial cell-type annotations together with *CPB1* and *CCND1* expression at interfaces between normal acinar cells and SPN tumor cells. (**E-G**) Pseudo-Time-Space analysis performed using stLearn, with acinar cells designated as the root population. Inferred spatial meta-trajectories are shown across the tissue section (**E**), with higher-magnification views of the transitions from acinar cells to CPB1+ tumor cells (**F**) and from CPB1+ to MYH11+ tumor cells (**G**).

## DISCUSSION

Our integrated scRNA-seq and spatial multiomic analysis of pancreatic SPNs identified three predominant tumor states with acinar-like, early EMT and Wnt/β-catenin, and advanced EMT transcriptional programs. The scFates scRNA-seq trajectory analyses suggested that acinar-like tumor cells represent an intermediate state between normal acinar cells and more mesenchymal tumor populations. Additionally, spatial transcriptomic profiling revealed patterns of acinar-like tumor cells concentrated near normal acinar tissue and EMT-associated states located deeper within the tumor. The stLearn spatial transcriptomic trajectory analysis further supported the developmental progression inferred from scFates. Together, these findings reveal distinct transcriptional states in SPN and identify a potential developmental trajectory from normal acinar cells to acinar-like tumor cells to EMT-associated tumor states, providing new insights into the biology of this poorly understood tumor.

This study’s findings build on previous molecular, transcriptomic, and histologic investigations of SPN. Prior molecular studies demonstrated that SPNs harbor near-universal activating *CTNNB1* exon 3 mutations and exhibit nuclear β-catenin accumulation as well as low somatic mutational burden (17, 19, 56). Consistent with these findings, SPN tumor cells showed enrichment of Wnt-associated genes, including *APCDD1*, *DKK3*, and *NKD1*. Additionally, the tumor states identified in the present study align with previously reported features of SPN. Ultrastructural studies using electron microscopy indicated that SPNs exhibit acinar differentiation, and the present study extends these findings by revealing a discrete acinar-like tumor population (26). Additionally, prior bulk transcriptomic investigations have reported evidence of EMT in SPN, including reduced E-cadherin expression and increased expression of N-cadherin, *TWIST2*, and *ZEB2* (33). Meng et al. also described a cell junction and adhesion meta-program in their scRNA-seq analysis of SPN (25). This study builds on these observations by identifying an early EMT-associated state (*SPARC*+/*CTNNB1*+) with increased Wnt/β-catenin signaling and a more advanced EMT state (*FN1*+/*LTBP4*+) with elevated TGF-β signaling, EMT transcription factor activity, and extracellular matrix remodeling. The *FOS+/JUN+* activated state also shares features with the stress-response meta-program previously described by Meng et al. (25). Furthermore, the spatial transcriptomic profiling extends prior histopathologic observations by identifying tumor states associated with histologic patterns. *MYH11*+ tumor cells, corresponding to the *SPARC*+/*CTNNB1*+ state, were enriched in pseudopapillary regions. The early EMT-associated program of these cells may contribute to the loss of cellular cohesion that gives rise to pseudopapillary structures (55). *FN1*+ tumor cells were enriched in dense tumor sheets, with a stronger mesenchymal program that may contribute to the invasive behavior observed in a subset of SPNs. Collectively, these findings extend prior molecular and histologic observations of SPN by defining distinct tumor states and identifying their spatial distributions.

The cell of origin of SPN had been elusive, with prior studies proposing pancreatic endocrine progenitor, ductal, genital-ridge, and neural-crest origins (12, 22, 25–27, 34, 57, 58). Ultrastructural and immunohistochemical studies have also suggested an acinar or exocrine origin based on evidence of pancreatic enzyme expression and acinar differentiation (26). In this study, consistent with this hypothesis, independent trajectory analyses using scFates and stLearn placed the acinar-like tumor state between normal acinar cells and EMT-associated tumor states along the inferred developmental trajectory. Spatial transcriptomic profiling also identified gradients extending from normal acinar tissue through *CPB1+* tumor cells toward other tumor populations. This relationship may have been overlooked in prior bulk RNA-seq studies, where acinar gene expression in tumor samples could reflect contamination from surrounding normal pancreatic tissue. Together, these results support a potential acinar origin of SPN and suggest that tumor development may involve a progressive loss of acinar identity and acquisition of EMT features.

This study has several limitations. First, the tumor states were defined by transcriptional profiles and have not been independently validated using protein assays. However, the identification of these states in both scRNA-seq and spatial transcriptomic analyses supports the reproducibility of these transcriptomic programs. Second, distinguishing acinar-like tumor cells from normal acinar cells was challenging because of their shared expression of acinar differentiation markers. The *PRSS1+/CPA1+* acinar-like population was classified as tumor based on its transcriptional similarity to other SPN tumor states in the scRNA-seq analysis. This classification was further supported by the spatial transcriptomic analysis, which identified a corresponding *CPB1+* acinar-like tumor state that clustered with other tumor cells. Third, the proposed acinar-lineage relationship remains inferential. However, both scRNA-seq and spatial transcriptomic trajectory analyses independently suggested a developmental progression from acinar cells toward tumor states. Spatial profiling also revealed gradients with acinar-like tumor cells concentrated near normal acinar tissue, providing further support for the proposed acinar-lineage model.

In summary, our integrated scRNA-seq and spatial multiomic analysis of SPN suggests a potential acinar origin for these tumors, with a developmental progression from normal acinar cells through an acinar-like tumor state toward increasingly EMT-associated states. Future studies are needed to further validate the proposed tumor states and their lineage relationships, along with further defining how SPN tumor states contribute to disease progression and tumor behavior. Together, these findings provide a new framework for understanding the cellular origins and development of this understudied pancreatic tumor.

## METHODS

### Tissue collection, dissociation, and library preparation for single-cell RNA sequencing

This study was performed under an institutional review board-approved protocol 80307 at Stanford University. FFPE tissue blocks from five patients with SPN of the pancreas were identified and retrieved from the Stanford University Department of Pathology archive. Each FFPE block was sectioned to generate two 25-μm tissue scrolls, which were processed using the FFPE Tissue Dissociation Kit for RNA Profiling (Miltenyi Biotec, #130-134-089) to generate single-cell/nuclear suspensions. Gene-expression libraries were prepared using the 10x Genomics Flex Apex protocol.

### Single-cell RNA sequencing data processing and quality control

Libraries were converted for compatibility with the Singular Genomics G4 platform and sequenced accordingly. Resulting FASTQ files were aligned on a per-sample basis using 10x Genomics Cell Ranger v8.0.1 against the GRCh38-2024-A human reference genome (59). The resulting HDF5-format count matrices were imported into Python as AnnData objects for downstream analysis (60, 61). Flex multiplexing was used to link each barcode with one of five sample tags: A-A01, A-A02, A-A03, A-A04, or A-A05. The corresponding numbers of assigned barcodes were 40,783, 14,207, 7,514, 6,879, and 17,470, respectively.

Gene-expression data were processed in Scanpy v1.11.2. Initial preprocessing was performed separately for each sample using Scanpy. Barcodes were retained if they contained at least 200 detected genes and no more than 20% mitochondrial transcripts (62). These cutoffs were chosen after comparing minimum gene thresholds of 100 and 200 and mitochondrial transcript thresholds of 10%, 20%, and 50%. Following filtering, 86,618 barcodes remained, accounting for 99.7% of the original dataset.

Raw counts were normalized to 10,000 counts per cell and log-transformed using log1p. The Seurat method was used to select 3,000 highly variable genes, followed by principal component analysis using 30 components. A nearest-neighbor graph was constructed, followed by Uniform Manifold Approximation and Projection (UMAP) (63). A low-confidence population was subsequently identified while analyzing tumor cells and excluded from further analysis, as described below.

### Data integration, clustering, and cell-type annotation

Harmony integration was performed on the 30 principal components using sample tag as the batch variable to account for potential technical differences among samples collected and stored over several years (harmonypy v2.0.0) (64). The Harmony-corrected output was then used to reconstruct the nearest-neighbor graph, generate a UMAP embedding, and perform Leiden clustering (65).

Leiden clustering was evaluated at resolutions ranging from 0.1 to 2.0. Cell identities were assigned based on cluster-enriched genes and canonical cell type markers. Cluster-enriched genes were identified using a one-versus-rest Wilcoxon rank-sum test implemented with sc.tl.rank_genes_groups.

### Identification of tumor-enriched genes

Genes enriched in tumor cells relative to other cell types were identified using a one-versus-rest Wilcoxon rank-sum test implemented with sc.tl.rank_genes_groups. The 10 highest-ranked genes are reported in **Supplementary Table S1**.

### Tumor-compartment subclustering and exclusion of a low-confidence population

Tumor cells were selected from the scRNA-seq dataset, and the Harmony-corrected principal components were used to construct a tumor-specific nearest-neighbor graph and UMAP embedding. Leiden clustering was performed across resolutions from 0.1 to 2.0.

One population consistently lacked distinct marker genes across clustering resolutions, with no significantly enriched genes identified by one-versus-rest Wilcoxon testing after Benjamini-Hochberg correction. These cells also had fewer detected genes, lower total counts, and lower mitochondrial counts. This population was therefore classified as low confidence and excluded from further tumor-specific analyses. In total, 17,543 cells, 26.4% of all tumor cells, were removed. Differential-expression and quality-control results supporting this exclusion are shown in **Supplementary Figure S1**.

A new nearest-neighbor graph was constructed for the remaining 48,947 tumor cells using Harmony-corrected components, followed by UMAP visualization. Leiden clustering was repeated and a final annotation at resolution 1.6 identified the tumor states. Tumor states were annotated based on enriched marker genes, Reactome pathway activity estimated using the decoupleR univariate linear model (ULM), and transcription factor activity inferred from CollecTRI regulons.

### Pathway analysis across tumor transcriptional states

Pathway activity was evaluated across the four tumor states using Reactome gene sets from the Molecular Signatures Database (MSigDB) C2:CP:REACTOME collection, release v2026.1 in a one-versus-rest design (66, 67). Per-cell pathway activity was calculated from log-normalized expression using the ULM implemented in decoupleR v2.1.4, with a minimum gene-set size of five genes, and compared between each state and the remaining states by Wilcoxon rank-sum testing with Benjamini-Hochberg correction (68). For visualization in **Figure 2D**, representative pathways were selected to highlight the predominant biological programs of each state. Mean pathway activity was then calculated for each tumor state and standardized across states separately for each pathway.

### Transcription factor activity analysis

Per-cell transcription factor activity was inferred from log-normalized expression using human CollecTRI regulons and the decoupleR univariate linear model (69). For the tumor-state analysis, activity was calculated across the four quality-filtered tumor states, and each state was compared with the remaining states using a one-versus-rest Wilcoxon rank-sum test with Benjamini-Hochberg correction. Transcription factors with positive differential activity and adjusted P < 0.05 were ranked by Wilcoxon statistic; mean activity values were row-standardized across states for visualization in **Figure 2E**.

### scFates trajectory inference and pseudotime analysis

Matched normal acinar cells and the four tumor states were combined into a transition object containing 56,152 cells and 18,132 genes. A neighbor graph and UMAP were generated from Harmony-corrected principal components (**Fig. 2F**).

Trajectory inference was performed with scFates v1.1.1. An elastic principal curve was fitted with scf.tl.curve using five nodes, the first 10 Harmony components, mu=0.1, and lambda=0.01. The trajectory was rooted in the *PRSS1*-high normal acinar region, and pseudotime was calculated with scf.tl.pseudotime(n_map=10, seed=42) (**Fig. 2G-H**) (70).

To assess patient-level variation, cells from each sample were visualized separately using UMAP embeddings derived from the Harmony-corrected neighbor graph. The trajectory and pseudotime inferred from the pooled dataset were then visualized for each patient (**Supplementary Fig. S2**).

### Singular G4X in situ multiomics tissue preparation and sequencing

Spatial profiling was performed on 29 FFPE tissue sections from 10 patients, including the five patients in the scRNA-seq cohort and five additional patients with SPN.

FFPE blocks were evaluated using corresponding H&E-stained sections to select tissue for spatial profiling. Blocks were sectioned at 5 μm onto gel pads, and selected tissue regions were transferred to functionalized glass slides according to the manufacturer’s protocol. Slides underwent deparaffinization, rehydration, and antigen retrieval, followed by hybridization with the Singular G4X breast cancer panel. The G4X panel included 309 genes and 16 protein markers, as well as an isotype control, which are listed in **Supplementary Tables S2 and 3**, respectively. Probe ligation and in situ rolling-circle amplification were subsequently performed. Slides were conditioned, framed, and loaded onto the G4X In Situ Multiomics instrument. Fluorescent H&E imaging, spatial RNA profiling, and multiplexed protein imaging were performed on the G4X platform.

### G4X cell segmentation and quality control

Initial cell segmentation was generated automatically by the G4X platform using Cellpose, after which Proseg-based segmentation was applied to refine cell boundaries (71, 72). The resulting data were imported into Python as SpatialData v0.5.0 and AnnData objects for downstream analysis (73). Quality control was conducted separately for each tissue section, retaining cells with at least 20 total counts and 5 detected genes. After segmentation and quality control, 3,445,381 cells across the 29 tissue sections were retained for downstream analysis.

Spatial coordinates and Proseg-derived cell boundaries were retained throughout the analysis to enable visualization of final annotations on the corresponding fluorescent H&E images. Additionally, spatial transcriptomic cell annotations and segmentation boundaries were visualized in QuPath 0.5.1 (74).

### G4X integration, dimensionality reduction, and cell-type annotation

Raw counts were preserved in a separate layer, while the expression matrix was normalized and log-transformed for downstream analysis. An unsupervised resolVI model implemented in scvi-tools v1.3.2 was fit to the raw-count layer, with tissue section specified as the batch variable (75). The model was trained for 25 epochs with a random seed of 1234. A nearest-neighbor graph using 15 neighbors and a UMAP embedding with min_dist=0.3 were then constructed from the learned resolVI latent representation. Expression values were then scaled to unit variance and zero mean, with values clipped at a maximum of 10. Leiden clustering was then performed and cell identities were assigned using canonical marker expression. Initial annotation resolved tumor, acinar, ductal, endothelial, fibroblast, mural, smooth muscle, lymphoid, and myeloid populations.

### Histologic evaluation and spatial visualization

Fluorescent H&E images generated by the G4X platform were reviewed. Representative regions demonstrating characteristic SPN morphologies were identified by a pathologist, including spindle cell, infiltrative, pseudopapillary, and high cellularity morphologies. For whole-section visualization, Proseg cell boundaries and final cell-type annotations were exported to QuPath 0.5.1 and overlaid on the corresponding fluorescent H&E images. All 29 profiled sections were displayed by patient in **Supplementary Figure S5**.

### Spatial immune cell annotation and protein visualization

Immune cells were classified into lymphoid and myeloid populations using canonical marker expression. Immune-cell subtype proportions were calculated for each patient (**Supplementary Fig. S3A-C**). To compare transcriptomic immune annotations with the protein modality measured by G4X, spatial protein intensity was visualized on representative sections. CD68 protein intensity was examined in a section containing a macrophage-enriched region, and CD3 protein intensity was examined in a section containing a T-cell-enriched region (**Supplementary Fig. S3D-E**). These protein measurements were used to validate the spatial transcriptomic annotations of immune cell populations.

### Identification of SPN tumor states in spatial transcriptomic analysis

To identify spatial populations corresponding to the tumor states defined with scRNA-seq, we compared differentially expressed genes from each scRNA-seq tumor state with those available in the spatial gene panel. Based on these shared markers, *CPB1*+, *MYH11*+, and *FN1*+ spatial populations corresponding to the *PRSS1*+/*CPA1*+, *SPARC*+/*CTNNB1*+, and *FN1*+/*LTBP4*+ scRNA-seq states were identified, respectively. These markers showed expression patterns consistent with their corresponding scRNA-seq tumor states (**Fig. 2B**) and distinguished the spatial tumor populations (**Fig. 4B**). The FOS+/JUN+ activated state could not be reliably identified because no sufficiently specific markers were available on the spatial panel.

### stLearn pseudotime spatial trajectory inference

To investigate spatial trajectories among SPN tumor states, spatial transcriptomic data were analyzed using stLearn v1.2.2 (76). Spatial pseudotime and trajectory analyses were performed using the pseudo-time-space framework, which integrates transcriptional similarity and spatial proximity to model transitions between cell populations within tissue sections. Acinar cells served as the root population, with trajectories constructed using eps=50 and nodes=16.

### Statistical analysis

Differential-expression analyses were performed using two-sided Wilcoxon rank-sum tests in Scanpy. Differences in pathway and inferred transcription factor activities were tested using one-versus-rest Wilcoxon rank-sum tests with Benjamini-Hochberg correction. An adjusted P value below 0.05 was considered statistically significant. Cell-type and tumor-state proportions were summarized descriptively.

## Graphics and illustrations

Figures and illustrations were created with BioRender and PowerPoint. Scanpy, Matplotlib, and Seaborn were used for computational data visualization, and QuPath 0.5.1 was used for visualization and export of cell-level spatial annotations over tissue images (77, 78).

## Data availability

The scRNA-seq and spatial multiomic data generated in this study have been deposited in the Gene Expression Omnibus (GEO) under accession numbers GSE355959 and GSE355948, respectively.

## ACKNOWLEDGEMENTS

First, we would like to thank the patients with solid pseudopapillary neoplasms of the pancreas who contributed to this study. We would also like to acknowledge the contributions of the Singular Genomics team. D.D. was supported by funding from the Damon Runyon Cancer Research Foundation, the American Cancer Society, the National Institutes of Health (NIH) Loan Repayment Program, and the John and Marva Warnock Faculty Scholar Award. D.S.F., R.F.R.T., M.K., and C.G. were supported by the Division of General Surgery, Department of Surgery, School of Medicine, Stanford University. M.K. and J.P.A. were supported by the Transplant Tissue Engineering Center of Excellence at Stanford University. M.K. was also supported by the Advanced Residency Training at Stanford Program. R.F.R.T. was also supported by the NIH Loan Repayment Program. M.T.L. was supported by the NIH, the U.S. Department of Defense, the Scleroderma Research Foundation, and the Wu Tsai Human Performance Alliance. This work was supported by the Stanford Research Computing Center at Stanford University.

## SUPPLEMENTARY FIGURE

**Supplementary Figure 1.**
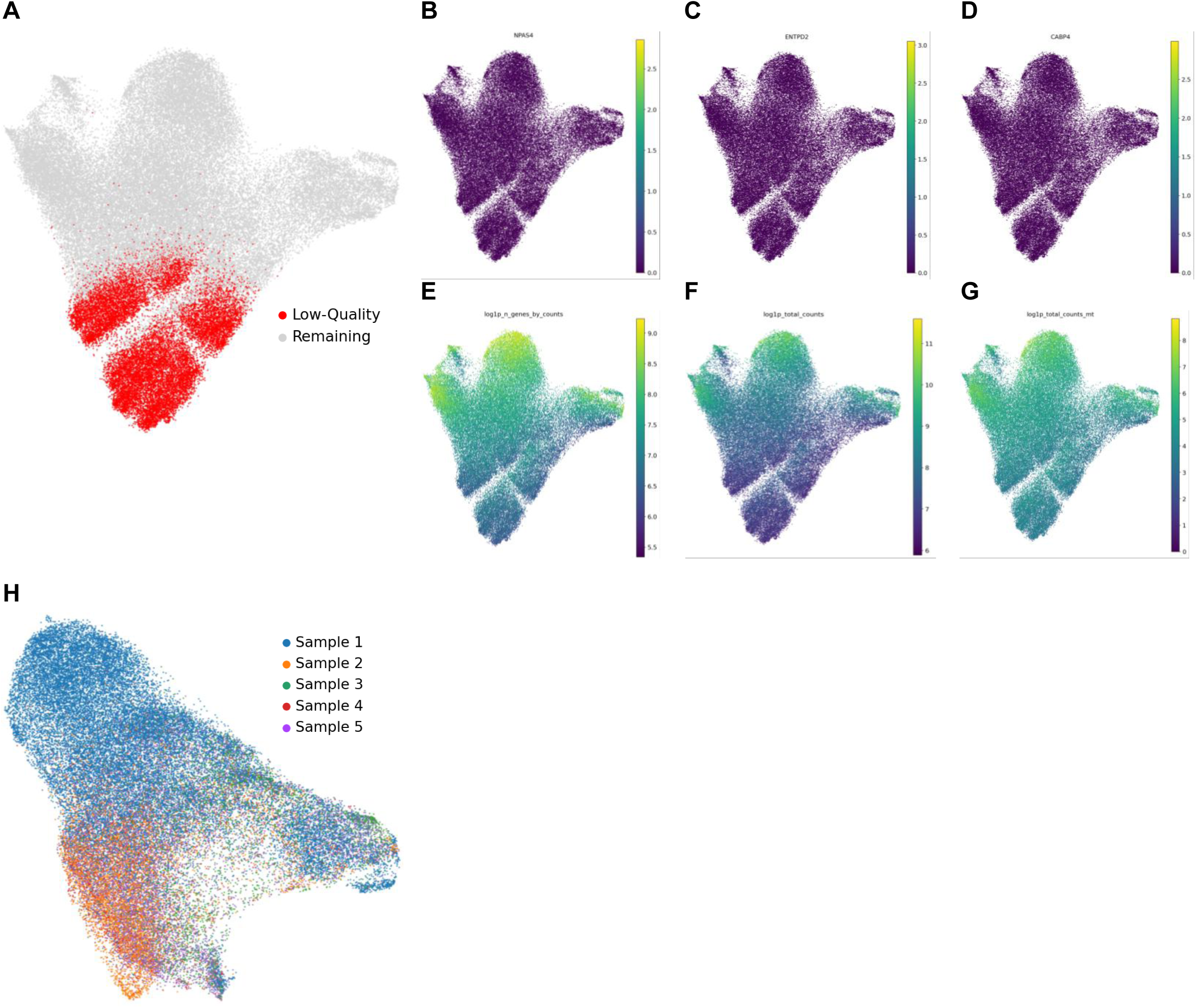
Quality control of the tumor-cell compartment. (**A**) Localization of the low-confidence population subsequently excluded from tumor-state analyses. (**B-D**) Expression of representative top-ranked genes from the low-confidence population, demonstrating the absence of a coherent cluster-specific transcriptional program. (**E-G**) Tumor-cell UMAPs colored by detected genes, total counts, and mitochondrial counts, showing that the low-confidence population has reduced counts for all of these metrics. (**H**) UMAP of the quality-filtered tumor-cell dataset colored by sample.

**Supplementary Figure 2.**
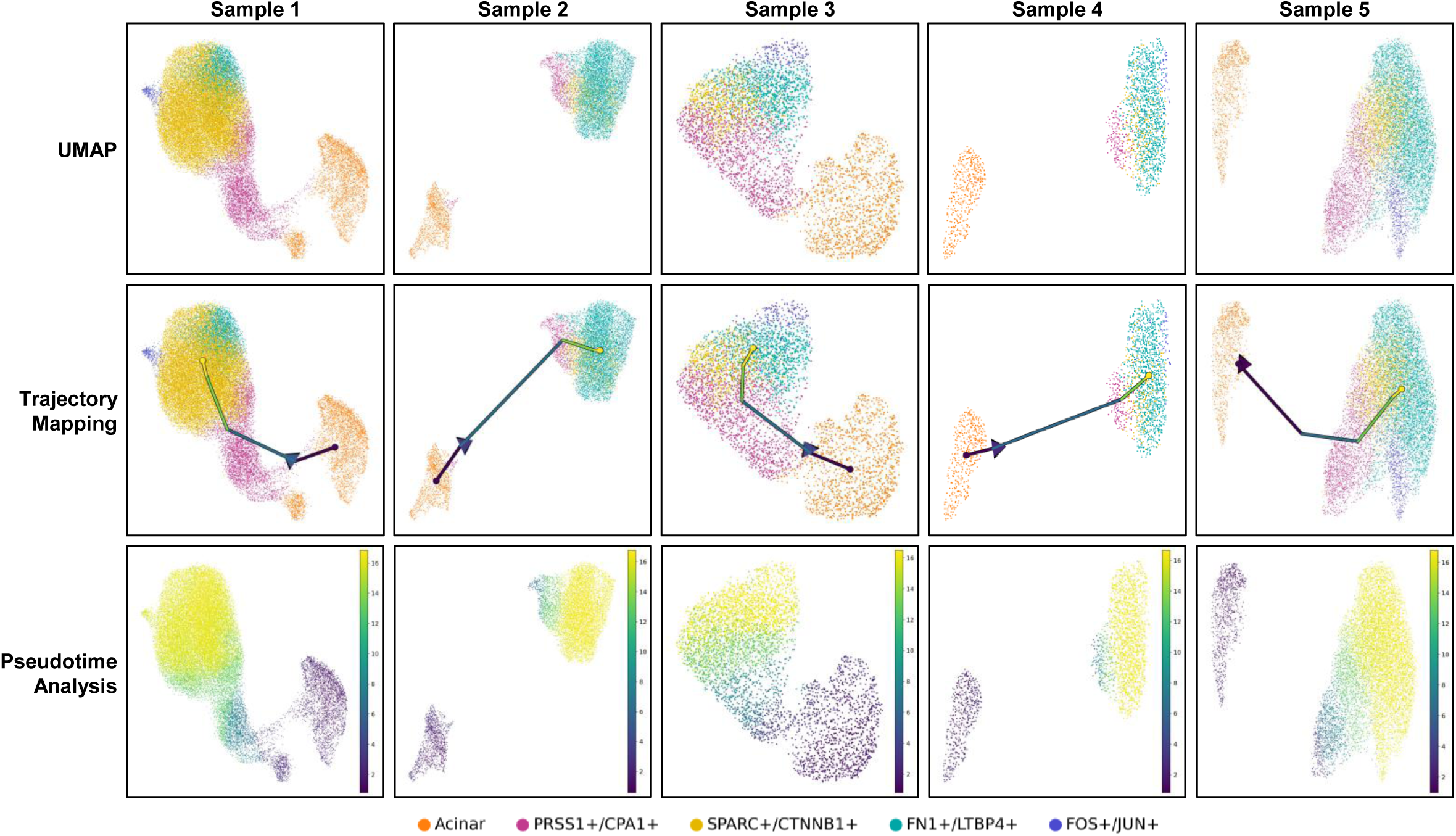
Trajectory analysis by patient sample. Patient-specific UMAPs of normal acinar cells and tumor cells colored by cell state, with the scFates trajectory and pseudotime displayed for each patient.

**Supplementary Figure 3.**
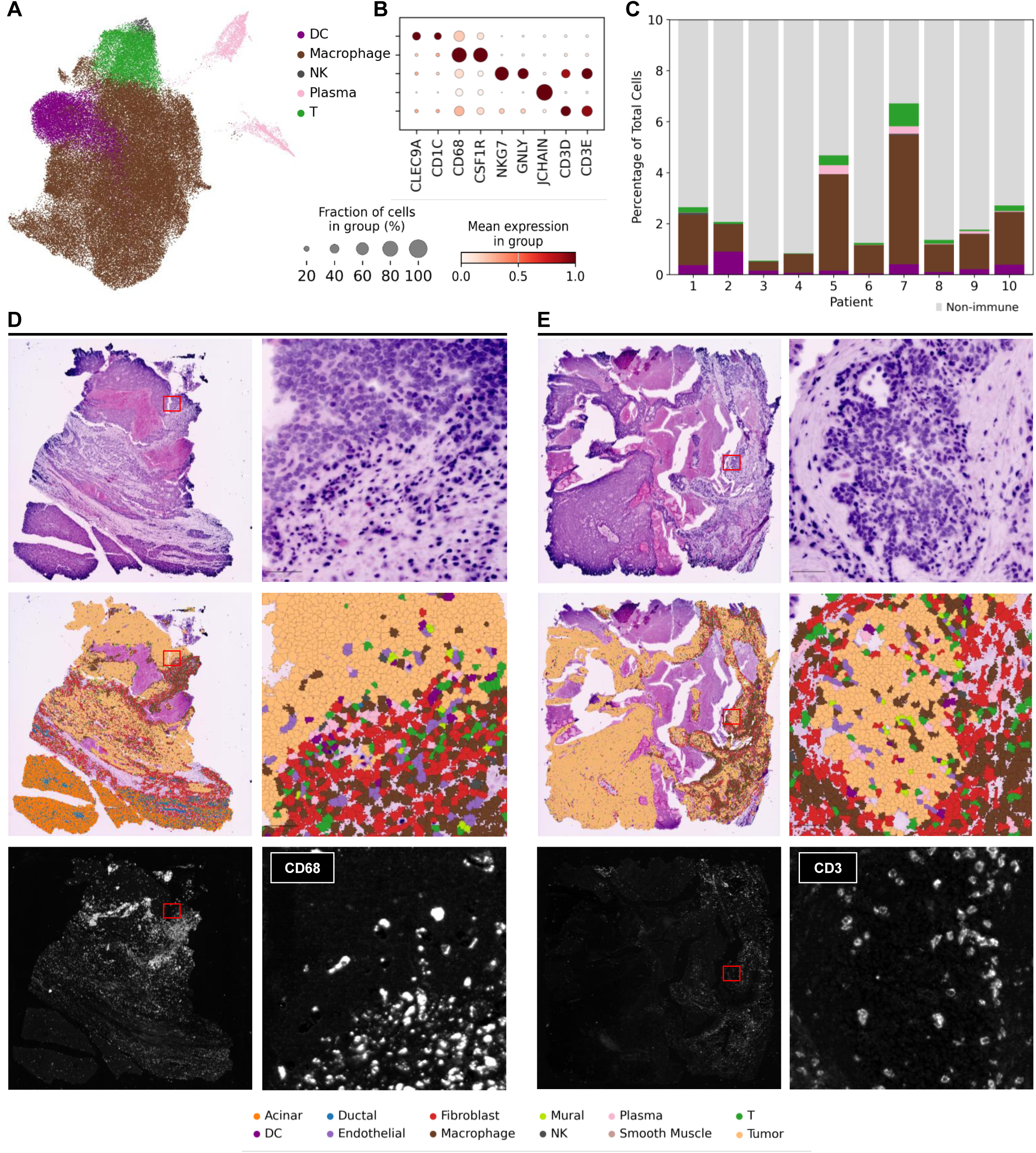
Spatial characterization of the SPN immune microenvironment. (**A**) UMAP of spatial immune cells colored by immune subtype. (**B**) Dot plot of canonical marker-gene expression across dendritic cells, macrophages, NK cells, plasma cells, and T cells. Dot size indicates the percentage of cells expressing each gene, and color indicates mean expression. (**C**) Immune population as a percentage of total cells by patient. (**D**) Representative section G03 showing fluorescent H&E, cell-type annotations, and CD68 protein intensity at low and high magnification. (**E**) Representative section H03 showing fluorescent H&E, cell-type annotations, and CD3 protein intensity at low and high magnification.

**Supplementary Figure 4.**
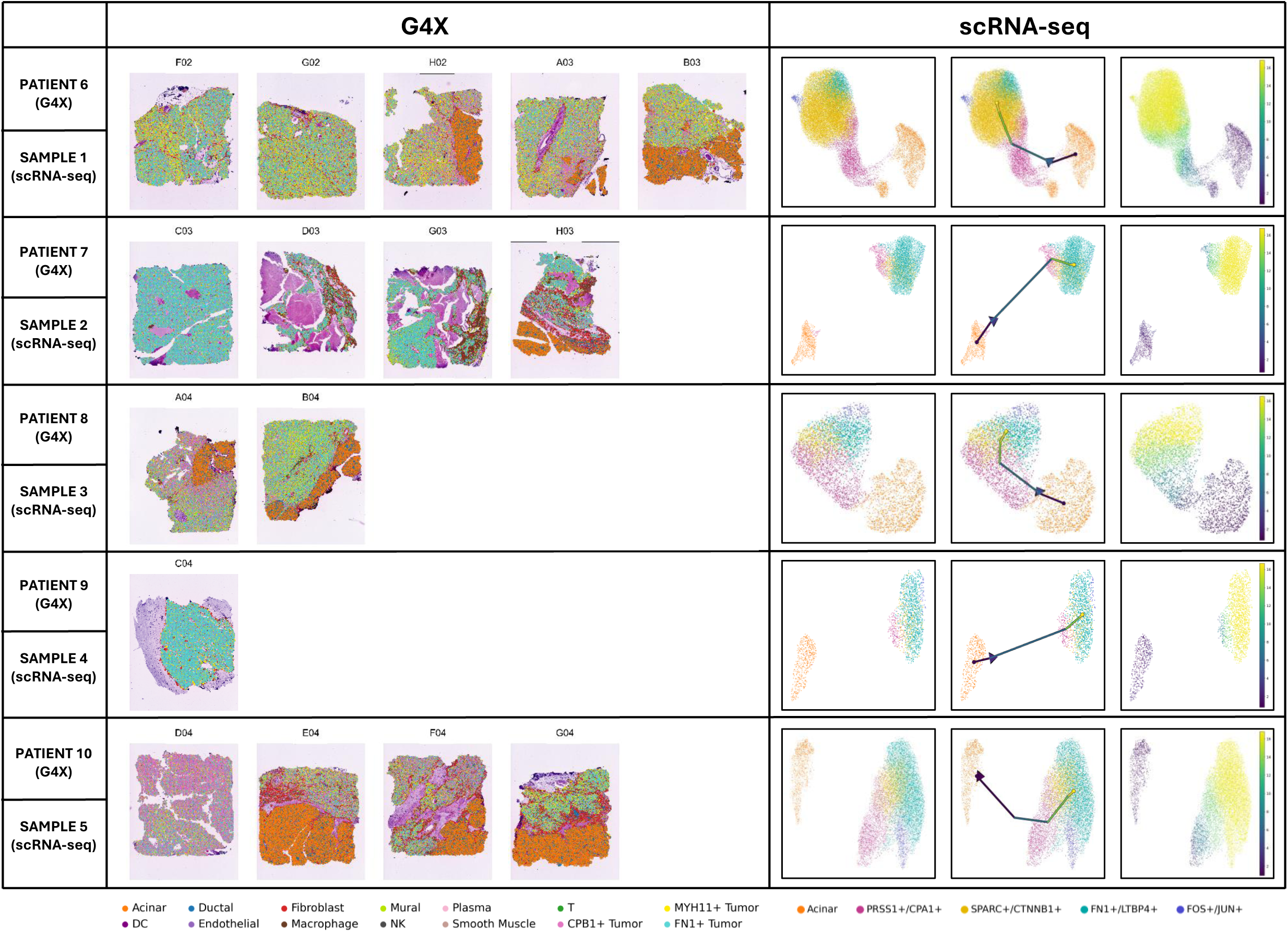
Comparison of matched spatial and scRNA-seq specimens. Spatial cell-type annotation maps from Patients 6-10 are shown alongside the corresponding scRNA-seq Samples 1-5. For each scRNA-seq sample, the UMAP embeddings show cell populations, inferred scFates trajectories, and pseudotime distributions.

**Supplementary Figure 5.**
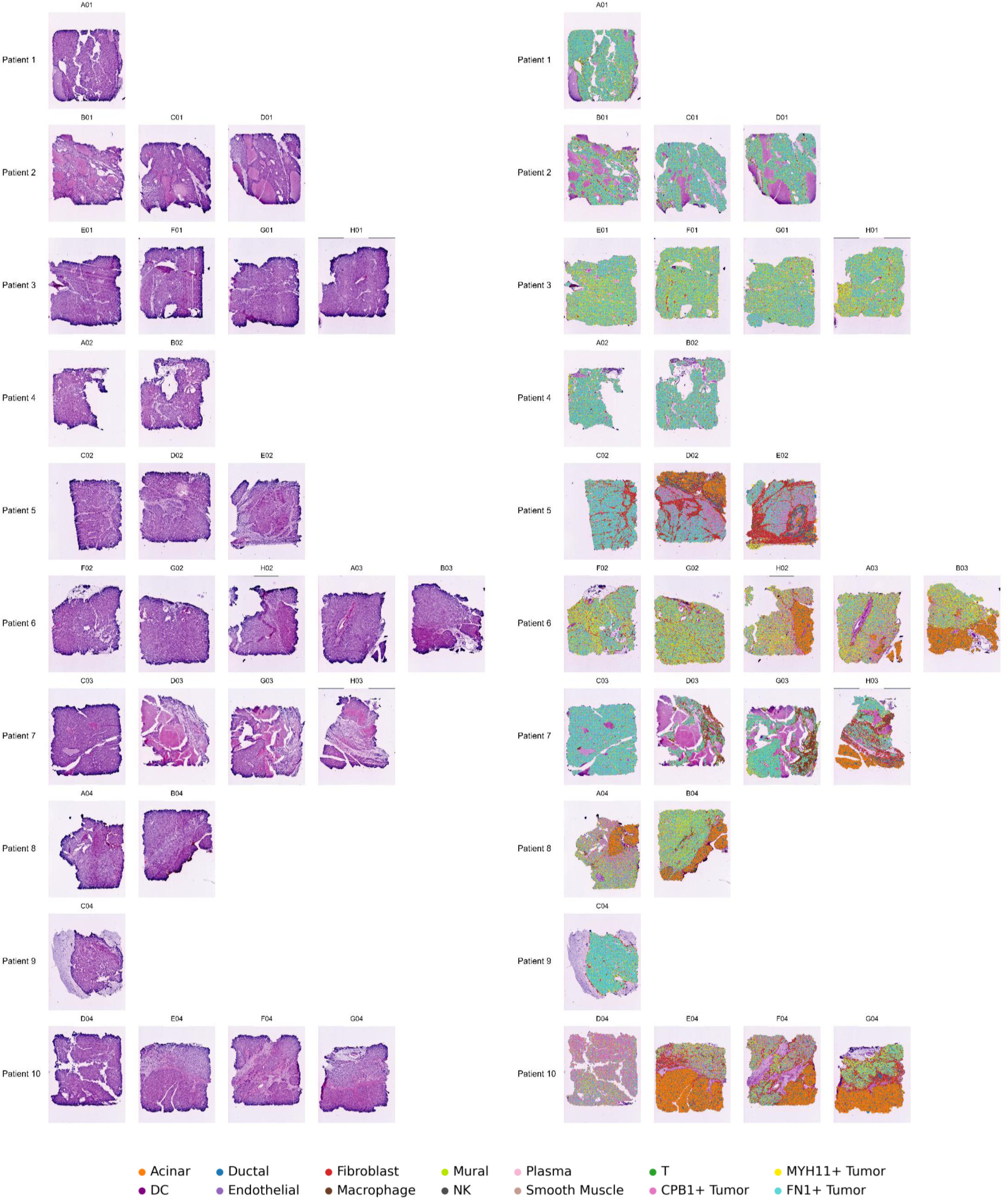
Spatial cell-type annotations across the SPN cohort. Fluorescent H&E images (left) and corresponding cell-type annotation maps (right) for all 29 G4X tissue sections, organized by patient.

## SUPPLEMENTARY TABLE LEGENDS

**Supplementary Table 1.** Top 10 tumor-enriched genes in the SPN scRNA-seq atlas. Genes were ranked using a one-versus-rest Wilcoxon rank-sum test comparing the Tumor compartment with all non-Tumor cells. Wilcoxon scores, log fold-changes, and adjusted P values are shown.

| **Rank** | **Gene** | **Wilcoxon score** | **Log fold-change** | **Adjusted P value** |
|---|---|---|---|---|
| 1 | APCDD1 | 177.369995 | 3.80 | 0.00e+00 |
| 2 | DKK3 | 173.820007 | 3.86 | 0.00e+00 |
| 3 | NKD1 | 166.399994 | 3.49 | 0.00e+00 |
| 4 | CCN3 | 164.850006 | 3.54 | 0.00e+00 |
| 5 | PDXK | 163.940002 | 3.33 | 0.00e+00 |
| 6 | APLP2 | 151.160004 | 2.83 | 0.00e+00 |
| 7 | SPOCK1 | 148.740005 | 3.37 | 0.00e+00 |
| 8 | ITM2C | 145.229996 | 2.82 | 0.00e+00 |
| 9 | STARD3 | 144.990005 | 3.12 | 0.00e+00 |
| 10 | SIM2 | 144.690002 | 3.44 | 0.00e+00 |

**Supplementary Table 2.** Genes included in the G4X spatial transcriptomic panel. Complete list of the 309 genes evaluated using G4X in situ multiomic profiling.

**Supplementary Table 3.** Protein markers included in the G4X spatial proteomic panel. Complete list of the 16 protein markers evaluated using G4X in situ multiomic profiling, along with the isotype control.

